# Dynamic proteomics reveals protein-specific responses to circadian synchronisation in skeletal muscle cells

**DOI:** 10.64898/2026.12.22.776079

**Authors:** Stuart J. Hesketh, Karyn A. Esser, Jatin G. Burniston

**Affiliations:** University of Lancashire, School of Medicine and Dentistry; University of Florida, Department of Physiology and Aging; Liverpool John Moores University, Research Institute for Sport and Exercise Sciences

**Author notes:** Corresponding author: University of Lancashire, School of Medicine and Dentistry, Victoria Street, Harrington Building, Preston, UK, PR1 2HE.

**Keywords:** Circadian rhythms, Skeletal muscle, Protein synthesis, Dynamic proteomics, Proteostasis, Deuterium

## Abstract

Skeletal muscle contains an intrinsic circadian clock that regulates metabolism and contractile function, yet how biological timing influences the synthesis of individual muscle proteins remains incompletely understood. We investigated whether circadian synchronisation influences the temporal organisation of protein synthesis in differentiated C_2_C_12_ myotubes. Measurements of *Bmal1* promoter activity and puromycin incorporation informed the selection of two 4 h sampling windows (24–28 h and 40–44 h, following dexamethasone synchronisation), during which protein synthesis was quantified using deuterium oxide labelling and mass spectrometry. Protein-mass-weighted fractional synthesis rate (FSR) of 149 consistently quantified proteins was 9.7 % higher in synchronised than non-synchronised myotubes at 40–44 h (P = 0.015), but not at 24–28 h (P = 0.770), with a synchronisation x window interaction of P = 0.054. Analysis of 63 proteins quantified using high-intensity peptide features identified five significant interactions following multiple-testing correction, including filamin A, myosin regulatory light chain 12B, and tropomyosin 4. No individual protein interactions remained significant following correction in the wider dataset of 334 proteins. However, exploratory functional analysis identified cytoskeletal and contractile proteins as exhibiting a distinct synthesis response (adjusted P = 0.008), with median protein-specific FSR shifting from 8.9 % lower in synchronised myotubes at 24–28 h to 12.4 % higher at 40–44 h. Weak correlations between synthesis and abundance responses highlighted the complementary information provided by dynamic proteomics. These findings identify temporal regulation of structural protein synthesis as a candidate mechanism linking the skeletal muscle clock to muscle homeostasis.

**Key points:**

- Skeletal muscle contains an intrinsic biological clock that regulates metabolism and muscle function, but how biological timing influences the synthesis of individual muscle proteins remains poorly understood.
- We used stable isotope labelling and mass spectrometry to investigate protein synthesis and abundance in cultured skeletal muscle cells following synchronisation of their biological clocks.
- Global fractional protein synthesis was higher in synchronised cells during the later sampling window, although evidence for a difference in the response between sampling windows was inconclusive.
- Individual proteins exhibited distinct synthesis responses, with the strongest functional evidence observed among proteins involved in cytoskeletal and contractile organisation.
- Differences in protein synthesis were poorly reflected by protein abundance, highlighting the value of measuring protein synthesis directly and suggesting that the timing of protein renewal may contribute to the structural maintenance of skeletal muscle.

## Introduction

The endogenous circadian timing system is an important regulator of skeletal muscle physiology (Dyar *et al*., 2018; Morena *et al*., 2026). Skeletal muscle fibres contain autonomous molecular clocks operating through transcriptional–translational feedback loops centred on the core clock proteins BMAL1, CLOCK, PER, and CRY (Partch *et al*., 2014; Takahashi, 2017). Disruption of the intrinsic muscle clock alters glucose metabolism (Harfmann *et al*., 2016), mitochondrial function (Schroder *et al*., 2015), muscle growth (Kelu *et al*., 2020), sarcomeric organisation (Riley *et al*., 2022), and force production (Gutierrez-Monreal *et al*., 2024). However, the mechanisms through which circadian timing contributes to the maintenance and renewal of the skeletal muscle proteome remain poorly understood.

Much of our understanding of circadian regulation in skeletal muscle has been derived from transcriptomic studies, which have identified rhythmic expression of genes involved in metabolism, protein translation, and contractile function (McCarthy *et al*., 2007; Dyar *et al*., 2014; Hodge *et al*., 2015). However, rhythmic gene expression does not necessarily translate into corresponding rhythms in protein abundance (Mauvoisin *et al*., 2014; Robles *et al*., 2014). This distinction is particularly important in skeletal muscle, where continual synthesis and degradation of proteins are required to maintain the highly organised contractile apparatus, preserve metabolic function, and facilitate adaptation to physiological stimuli (Sartori *et al*., 2021; Egan & Sharples, 2022). Protein abundance reflects the balance between synthesis and degradation and may therefore conceal temporal changes in protein turnover (Hesketh *et al*., 2021).

Increasing evidence suggests that circadian regulation extends beyond transcription to include the direct regulation of protein translation and degradation (Lipton *et al*., 2015; Seinkmane *et al*., 2024; Kelu & Hughes, 2025). Indeed, recent evidence in mice demonstrates temporal differences in basal skeletal muscle protein synthesis and anabolic signalling (Mishima *et al*., 2025). However, global measurements of protein synthesis cannot distinguish whether these responses occur uniformly across the proteome or differ according to protein function. Stable isotope-based dynamic proteomics addresses this limitation by quantifying the incorporation of isotopic tracers into newly synthesised proteins, enabling measurement of synthesis rates for individual proteins. Previous applications in skeletal muscle have provided insight into proteome remodelling during exercise adaptation (Hesketh *et al*., 2020; Stead *et al*., 2025), myogenic differentiation (Stansfield *et al*., 2021), and cellular ageing (Brown *et al*., 2022). Whether circadian timing similarly influences the synthesis of individual muscle proteins remains unclear.

The present study therefore investigated whether synchronisation of the intrinsic skeletal muscle clock influenced global and protein-specific synthesis rates in differentiated C_2_C_12_ myotubes. Measurements of *Bmal1* promoter activity and puromycin incorporation were used to identify biologically relevant sampling windows, before dynamic proteomics using deuterium oxide (D_2_O) labelling was employed to quantify protein synthesis and abundance in synchronised and non-synchronised myotubes. We hypothesised that circadian synchronisation would influence the temporal pattern of protein synthesis, that responses would differ according to protein function, and that these differences would not necessarily be reflected in protein abundance.

## Methodology

### Cell culture

Similar to previous work (Kemler *et al*., 2020), low passage (4-6) C_2_C_12_ myoblast cells (ATCC; Rockville, MD, USA) were resuscitated from liquid nitrogen and cultured at 1 × 10^6^ cells mL^−1^ in 5 % CO_2_, 95 % humidity at 37 °C. Cells were maintained in 150 mm cell culture dishes in growth media consisting of Dulbecco’s Modified Eagle’s Medium (DMEM) supplemented with 10 % fetal bovine serum (FBS) and 1 % penicillin-streptomycin (P/S), 2 mM L-glutamine and 1 mM sodium pyruvate. 16 biological replicates of C_2_C_12_ cells were grown to 90 % confluency, washed twice in phosphate buffered saline (PBS; 10 mM phosphate buffer, 2.7 mM KCL, 137 mM NaCl, pH 7.4; Sigma-Aldrich, Dorset, UK), then reseeded at 100 000 cells mL^−1^ on 35 mm cell culture dishes. For cell differentiation, the medium was changed to differentiation medium (DM) consisting of DMEM supplemented with 2 % horse serum (HS) and 1% P/S, and 1 mM of sodium pyruvate. Cells were differentiated for 6 days to form mature myotubes before experiments were performed. The purpose of dexamethasone treatment was to align the phase of autonomous circadian clocks across the myotube population. In cultured myotubes, individual cellular clocks remain functional under basal conditions, but they are not synchronised with one another across the dish. Consequently, circadian or time-of-day variation can be obscured when measurements are made from the whole culture. The non-synchronised condition was therefore included to provide a comparison in which cellular clocks were present but not phase aligned, whereas dexamethasone synchronisation allowed population level circadian variation to be assessed for the synchronised cells only. As such, half of the biological replicates (n = 8) were then treated with 1 µM dexamethasone (Sigma-AldrichD2915) in DM for 90 min for the synchronisation of circadian clocks across all cells/myotubes in the dish (Balsalobre *et al*., 2000). After treatment, cells were washed with PBS and received fresh DM. No further medium changes were performed before harvesting to avoid introducing additional synchronising stimuli, particularly in non-synchronised cultures. Biological replicates were then randomly allocated to one of four groups (n = 4, in each); a post 24 h synchronised group (S24), post 24 h non-synchronised group (NS24), post 40 h synchronised group (S40) or post 40 h non-synchronised group (NS40), see Figure 1C.

**Figure 1.**
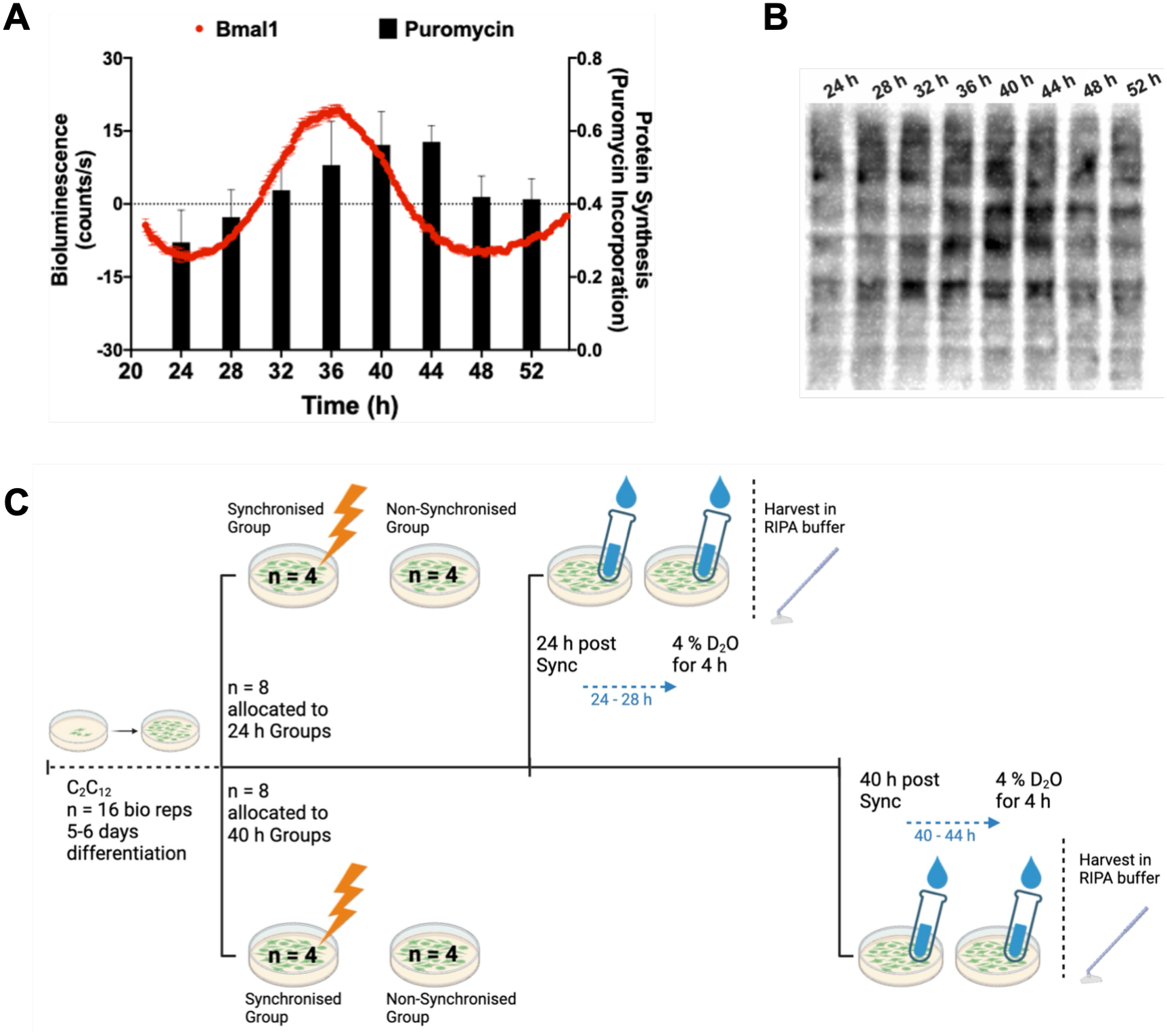
Selection of circadian sampling windows and experimental workflow for dynamic proteomic analysis of C_2_C_12_ myotubes. (A) Temporal variation in global protein synthesis relative to circadian clock activity in dexamethasone-synchronised Bmal1:LUC C_2_C_12_ myotubes. Circadian clock activity was assessed by Bmal1 promoter-driven bioluminescence (red points; left y-axis), and global protein synthesis by puromycin incorporation following a 1 h pulse (black bars; right y-axis). Values represent mean ± SEM from three independent biological replicates. (B) Representative anti-puromycin immunoblot showing temporal variation in puromycin incorporation between 24 and 52 h following synchronisation. (C) Experimental design for dynamic proteomic analysis. Differentiated C_2_C_12_ myotubes were allocated to synchronised (S) or non-synchronised (NS) conditions and labelled with 4 % D_2_O during either the 24–28 h or 40–44 h sampling window (n = 4 per group at allocation). Cells were subsequently harvested for mass spectrometry-based analysis of protein abundance and synthesis.

### Generation of stable transfected C_2_C_12_ cells

Stable C_2_C_12_ cells were generated using non-viral DNA transposon. The Bmal1P-Luc reporter gene contains the wildtype mouse Bmal1 promoter sequence starting 394 bp upstream of the transcription start (TSS) and ending 154 bp downstream of the TSS and was a gift from Dr John Hogenesch (Sato *et al*., 2004). Bmal1P-Luc was subcloned into a modified version of pminiTol2 plasmid (removal of CMV promoter and addition of pSV40neo cassette), a gift from Stephen Ekker (Addgene plasmid # 31829; http://n2t.net/addgene:31829; RRID:Addgene_31829). The transposase pCMV-Tol2 was a gift from Stephen Ekker (Addgene plasmid # 31823; http://n2t.net/addgene:31823; RRID:Addgene_31823) (Balciunas *et al*., 2006). Transfected cells were selected for integration of the transgene over the course of one week with G418 (2 mg/ml). Clones that tested positive for transgene integration and that showed sustained bioluminescence oscillations with a period length of 23–24 h were further cultivated. For the initial experiments three different clones were used to generate the data for each time point (Figure 1A). We utilised multiple stable clones to exclude the possibility that observed results were influenced by the transgene integration into the genome. It is known that in mice Bmal1 expression in skeletal muscle peaks during transition from the dark (active) to the light (resting) phase, while the trough happens when the animals transition from the light to the dark phase (McCarthy *et al*., 2007). However, C_2_C_12_ cells do not receive an entraining light/dark stimulus. For this reason, we decided to temporally align in vitro experiments with the occurrence of peaks and troughs of Bmal1 expression as seen in Figure 1A.

### Bioluminescence recording

Experiments were performed on day 4-5 days post differentiation. Initial experiments assessed the time course of puromycin incorporation into cellular protein, and its disappearance from cells upon removal from the culture media, both in the presence and absence of cycloheximide (CHX; final concentration 25 ng/ml). For puromycin incorporation, cells were incubated for 1-24 h with puromycin (final concentration 1 mM), after which cells were harvested in RIPA buffer (0.5 M Tris-HCl, pH 7.4, 1.5 M NaCl, 2.5 % deoxycholic acid, 10 % NP-40, 10 mM EDTA) for Western blot analysis (see below). To determine the rate of puromycin loss from cells, myotubes were incubated for 24 h with puromycin, then cells were harvested and assessed for protein content via BCA protein assay.

For real-time bioluminescence recording, myotubes were washed with PBS after the DEX treatment and switched to recording medium: DMEM without phenol red (Caisson DML12-500 ml) supplemented with 2 % HS, 1 mM sodium pyruvate, 1 % P/S and 0.1 mM Luciferin. Dishes were vacuum-sealed with a microscopy glass coverslip and placed into the Lumicycle 32 (Actimetrics,Wilmette, IL). Real-time bioluminescence recording was performed with a sampling frequency of every 10 min for at least four consecutive days as previously described in detail by our previous work (Wolff & Esser, 2012; Kemler *et al*., 2020). We removed the first 24 h of baseline-subtracted raw data, due to the expected measurement fluctuations within the first 24 h of recording. Trimmed data were analysed using JTK Cycle (RRID:SCR 017962) to determine phase (lag), period length, and amplitude. The Benjamini–Hochberg multiple comparison adjusted P value was used to assess the quality of the curve fit. For the cell culture myotube experiments we included at least three biological replicates for each time point and three to five technical replicates for each biological replicate group. No in vitro data were excluded.

### Western blot analysis

To understand the diurnal fluctuation of protein synthesis, the stable C_2_C_12_ cell described above were grown to the same stage of differentiation and synchronised using dexamethasone as per the experimental protocol the C_2_C_12_ myoblasts were subject to, Figure 1B. In brief, circadian clocks were synchronised in the stable line Bmal1:Luc cells by exposure to dexamethasone (1 µM) in DM for 90 minutes. 24 hours after clock synchronisation, and for every 4 h until 52 h post synchronisation, cells were harvested in triplicate (n = 3 biological replicates). For harvest, myotubes were washed with ice-cold PBS and then lysed with RIPA buffer using a cell scraper. 10 ug of protein from whole-cell lysates were loaded into each well for denaturing polyacrylamide gel electrophoresis (SDS-PAGE, 10%). Proteins were transferred with a semidry apparatus onto PVDF membrane and then blotted with anti-puromycin antibody (Sigma MABE343, mouse source, 1:1000). Secondary antibody goat anti-rabbit IgG (H + L) HRP (1:10000) were applied and the blot was visualised by using Bio-Rad imager and software (v6.0.1).

### Deuterium labelling

To determine whether deuterium oxide (D_2_O) influenced circadian clock function, Luc:Bmal1 stable C_2_C_12_ myoblasts were differentiated into myotubes and exposed to differentiation medium supplemented with 0, 2, 4, 8 or 12 % (v/v) D_2_O for either 4 h (Figure S4) or 24 h (Figure S5) (n = 3 biological replicates per condition). Circadian bioluminescence recordings demonstrated that D_2_O had no detectable effect on circadian oscillation phase or period across the concentration range tested (Figures S4 and S5), confirming that D_2_O could be used as an isotopic tracer without measurably perturbing the intrinsic skeletal muscle circadian clock. Following this validation, isotopic labelling of newly synthesised proteins in the experimental groups (S24, NS24, S40 and NS40) was achieved by supplementing differentiation medium with 4% (v/v) sterile 99.8 % D_2_O (Sigma-Aldrich, Dorset, UK), consistent with previous studies (Stansfield *et al*., 2021; Brown *et al*., 2022). Cells were incubated in differentiated medium supplemented with 4 % D_2_O for the final 4 h, corresponding to either 24–28 h or 40–44 h following dexamethasone synchronisation (Figure 1C). At the end of the labelling period, cells were harvested for proteomic analysis. Myotubes were defined as differentiated cells containing three or more myonuclei.

### Proteomic analysis

Cells were washed twice with ice cold PBS, prior to incubation on ice in 250 µL/well RIPA buffer (0.5 M Tris-HCL, pH 7.4, 1.5 M NaCl, 2.5 % deoxycholic acid, 10 % NP-40, 10 mM EDTA) for 5 min. Cells were then harvested using a cell scraper and stored at −80 °C. The protein concentration of harvested samples was measured using a bicinchoninic acid (BCA) protein assay (Pierce, Rockford, IL) against bovine serum albumin (BSA) standards (0–2 mg mL^−1^) prepared in RIPA buffer. Proteins were digested consistent with previous work (Hesketh *et al*., 2016, 2020; Stead *et al*., 2020, 2025). Briefly, lysates containing 100 µg protein were digested with sequence grade trypsin (Promega; Madison, WI, USA) using the filter aided sample preparation (FASP) method (Wiśniewski, 2016). Aliquots, containing 4 µg peptides, were desalted using C18 Zip-tips (Millipore, Billercia, MA, USA) and resuspended in 0.1 % formic acid in preparation for liquid chromatography-mass spectrometry (LC-MS/MS) analysis. Peptide mixtures were analysed using an Ultimate 3000 RSLC nano liquid chromatography system (Thermo Scientific) coupled to Q-Exactive orbitrap mass spectrometer (Thermo Scientific). Samples were loaded on to the trapping column (Thermo Scientific, PepMapTM 100, 5 μm C18, 300 μm × 5 mm), using ulPickUp injection, for 1 minute at a flow rate of 25 μl/min with 0.1 % (v/v) TFA and 2 % (v/v) ACN. Samples were resolved on a 150 mm analytical column (Easy-Spray C18 75 μm, 2 μm column) using a gradient of 97.5 % A (0.1 % formic acid) 2.5 % B (79.9 % ACN, 20 % water, 0.1 % formic acid) to 50 % A 50 % B over 90 min at a flow rate of 300 nl/min. The data-dependent selection of the top-10 precursors selected from a mass range of m/z 300-1600 was used for data acquisition consisted of a 70,000-resolution full-scan MS scan at m/z 200 (AGC set to 3e6 ions with a maximum fill time of 240 ms). MS/MS data were acquired using quadrupole ion selection with a 3.0 m/z window, HCD fragmentation with a normalized collision energy of 30 and in the orbitrap analyzer at 17,500-resolution at m/z 200 (AGC target 5e4 ion with a maximum fill time of 80 ms). To avoid repeated selection of peptides for MS/MS, the program used a 30 s dynamic exclusion window.

### Label free quantification of protein abundance

Label-free quantitation was performed using Progenesis Quantitative Informatics for proteomics (Nonlinear Dynamics,Newcastle, UK), as previously described (Hesketh *et al*., 2020; Stead *et al*., 2025). MS/MS spectra were exported in Mascot generic format and searched against the Swiss-Prot database restricted to “Mus musculus” (17 006 sequences) using a locally implemented Mascot (www.matrixscience.com) server (version 2.2.03). The enzyme specificity was trypsin allowing one missed cleavage, carbamidomethyl modification of cysteine (fixed), deamidation of asparagine and glutamine (variable), oxidation of methionine (variable). M/Z error tolerances of 10 ppm for peptide ions and 20 ppm for fragment ion spectra were used. The Mascot output (xml format), restricted to non-homologous protein identifications was recombined with MS profile data in Progenesis. Peptide ion intensities were log_2_-transformed, median centred, and aggregated to protein-level relative abundance estimates using robust summarisation implemented in QFeatures. Absolute protein mass was estimated using the Total Protein Approach (Wiśniewski *et al*., 2014), whereby the proportion of MS signal attributable to each protein was scaled to the protein yield of each well measured by BCA assay. Protein quantification required at least two unique peptide sequences.

### Calculation of protein synthesis rates

Peptide mass isotopomer intensities (m0–m3) were extracted from MS spectra using Progenesis Quantitative Informatics, as done previously (Hesketh *et al*., 2020; Stead *et al*., 2025). Peptide features were retained when each isotopomer intensity exceeded 50 counts. The fractional abundance of the monoisotopic peak (*f*m0) was calculated as:

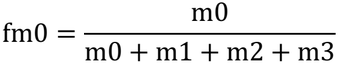

In the absence of experimentally measured unlabelled isotopomer distributions, baseline distributions were predicted from peptide elemental composition using the BRAIN algorithm (Dittwald *et al*., 2013). Fully labelled isotopomer distributions were predicted using binomial deuterium incorporation, the corrected medium deuterium enrichment (0.04) and amino acid-specific deuterium incorporation sites established for cultured cells (Alamillo *et al*., 2025).

The fractional synthesis rate constant (k, h^-1^) was calculated from the exponential decrease in fm0 towards its predicted plateau:

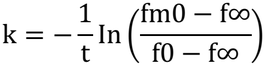

where t was the labelling duration (4 h), f0 the predicted unlabelled monoisotopic fraction and f∞ the predicted fully labelled monoisotopic fraction. Protein-specific k was calculated as the median of peptide-specific estimates, requiring at least two unique peptide sequences. Valid positive protein-level estimates were retained for subsequent analysis. Fractional synthesis rate (FSR) was expressed as 100 x k (%/h), and absolute synthesis rate (ASR) was estimated by multiplying k by the estimated protein mass.

### Statistical analyses

Statistical analyses were performed in R (version 4.5.1). Data are presented as mean ± standard error of the mean (SEM), unless otherwise stated. One biological replicate was lost during processing, leaving 15 independent biological samples (NS 24–28 h, n = 4; S 24–28 h, n = 3; NS 40–44 h, n = 4; S 40–44 h, n = 4). Proteins included in the abundance analysis were quantified in at least two biological samples per experimental group. The full set of synthesis data comprised 334 proteins meeting these criteria and possessing valid FSR estimates in at least two samples per group. More stringent filtering of peptide features with summed isotopomer intensities (m0–m3) exceeding 10^6^ counts yielded a subset of 63 ‘high-intensity’ proteins.

Global protein synthesis was assessed using 149 proteins consistently quantified across all samples. Protein-mass-weighted FSR (%/h) was calculated as 100 times the sum of protein-specific synthesis rate constants (k, h^-1^) multiplied by their estimated masses, divided by their summed mass. Total absolute synthesis rate (ASR, µg/well/h) was calculated by summing protein-specific ASRs. Sensitivity analysis was performed using the 36 proteins consistently quantified following high-intensity peptide filtering. Global and protein-specific outcomes were analysed on the log_2_ scale using robust linear models implemented in msqrob2 (Bioconductor), incorporating synchronisation, labelling window, and their interaction. Contrasts examined differences between S and NS cultures within each window, differences between windows within each condition, and the synchronisation x window interaction. Model derived percentage differences were obtained by back transforming log_2_ effect estimates. Global comparisons were reported using unadjusted P values.

Multiple testing was controlled within each protein-specific contrast using Storey q values for the wider dataset and Benjamini–Hochberg (BH) correction for the high-intensity dataset, with corrected values < 0.05 considered significant. Nominal associations (P < 0.05) were interpreted as exploratory. Comparisons between synchronised and non-synchronised myotubes at each labelling window are presented with unadjusted P values and 95 % Wald confidence intervals. Agreement between filtering approaches was assessed using directional concordance and Pearson and Spearman correlations of interaction estimates. Relationships between synthesis and absolute or relative abundance interaction estimates were assessed using Pearson correlation. Selected proteins from the complete dataset were assigned to seven functional classes using gene symbol matching rules (Supplementary Table S5). Synchronisation effects at each labelling window and their interaction estimates were summarised using medians, interquartile ranges (IQRs) and proportions of positive effects. Competitive comparisons used two-sided Wilcoxon rank sum tests of protein-level interaction t statistics within each class against those of the remaining quantified proteins, with BH correction across seven classes.

Gene Ontology (GO) biological process analysis used the same competitive testing approach, with proteins mapped to mouse GO annotations using org.Mm.eg.db and GO.db. Rank biserial effect sizes were calculated for functional class and GO comparisons, with BH correction across all tested GO terms. The eight GO terms with the lowest unadjusted P values were selected for graphical presentation. Functional class and GO analyses were exploratory and did not explicitly account for interprotein correlations.

## Results

### Circadian timing was used to define experimental sampling windows for dynamic proteomic analysis

To establish biologically relevant sampling windows for dynamic proteomic analysis, we first examined the relationship between Bmal1 expression as a read-out of circadian clock function as well as global protein synthesis in differentiated Bmal1:LUC C_2_C_12_ myotubes. As noted in methods, a brief treatment with dexamethasone was used to synchronise the intrinsic circadian clocks across the myotube population. Bmal1 promoter-driven bioluminescence displayed a clear oscillatory profile between 24 and 52 h post-synchronisation, with a peak occurring approximately 36-40 h and the lowest point occurring around 24 h post synchronisation (Figure 1A). Puromycin incorporation, used as an independent proxy for global protein synthesis, also varied across the same temporal window, with greater incorporation observed at timepoints after Bmal1:Luc peak and lower levels around the trough of Bmal1:LUC (Figure 1A,B). Together, these data identified temporally distinct windows differing in both Bmal1 reporter activity and global protein synthesis.

Accordingly synchronised and non-synchronised C_2_C_12_ myotubes were sampled during two deuterium oxide (D_2_O) labelling windows: 24–28 h (nadir/trough) or 40–44 h (acrophase/peak) after dexamethasone synchronisation (Figure 1C). Each experimental condition contained four biological replicates at the point of allocation. Newly synthesised proteins were labelled using 4 % D_2_O throughout each 4 h sampling window, after which cells were harvested for mass spectrometry-based analysis of protein abundance and dynamic protein synthesis.

Exposure of differentiated Bmal1:LUC myotubes to 0, 2, 4, 8 or 12 % D_2_O for either 4 h or 24 h did not measurably alter circadian reporter rhythms, period or phase (Figures S4 and S5). These observations supported the use of 4 % D_2_O for subsequent protein synthesis measurements.

### Global protein synthesis following circadian synchronisation

To determine whether circadian synchronisation influenced global protein synthesis, we examined synthesis rates at both the global and individual protein levels. For the global analyses, we calculated the protein-mass-weighted fractional synthesis rate (FSR, %/h) for 149 proteins consistently quantified across all 15 biological samples. Restricting the analysis to proteins quantified in every sample ensured that synthesis was compared across a consistent protein pool. FSR provides an estimate of the rate of protein synthesis relative to the existing protein pool, expressed as a percentage per hour. Weighting individual protein synthesis rates according to their estimated mass accounts for the greater contribution of abundant proteins to global protein synthesis. Protein-specific synthesis responses were examined using two complementary approaches (i) an exploratory analysis of 334 proteins quantified in a minimum of two biological samples per experimental group, and (ii) a more stringently filtered analysis of 63 proteins generated using high-intensity peptide features (summed isotopomer signal intensity >10^6^ counts) to improve measurement reliability. The high-intensity data were also used to assess the sensitivity of global synthesis estimates to peptide filtering.

At 40–44 h, FSR was 9.7 % higher in synchronised than non-synchronised myotubes (2.48 ± 0.08 versus 2.26 ± 0.03 %/h; P = 0.015; Figure 2A), whereas no significant difference between synchronisation groups was observed at 24–28 h (2.32 ± 0.03 versus 2.34 ± 0.07 %/h; P = 0.770). When comparing the two labelling windows within each condition, FSR at 40-44 h was numerically higher than at 24-28 h in synchronised myotubes (+6.8 %; P = 0.087) but lower in non-synchronised myotubes (−3.6 %; P = 0.290). Neither of these temporal comparisons reached statistical significance, althouh the synchronisation x window interaction approached significance (P = 0.054). The direction of the temporal difference in FSR in synchronised myotubes was consistent with the greater puromycin incorporation observed during the later sampling window (Figure 1A).

**Figure 2.**
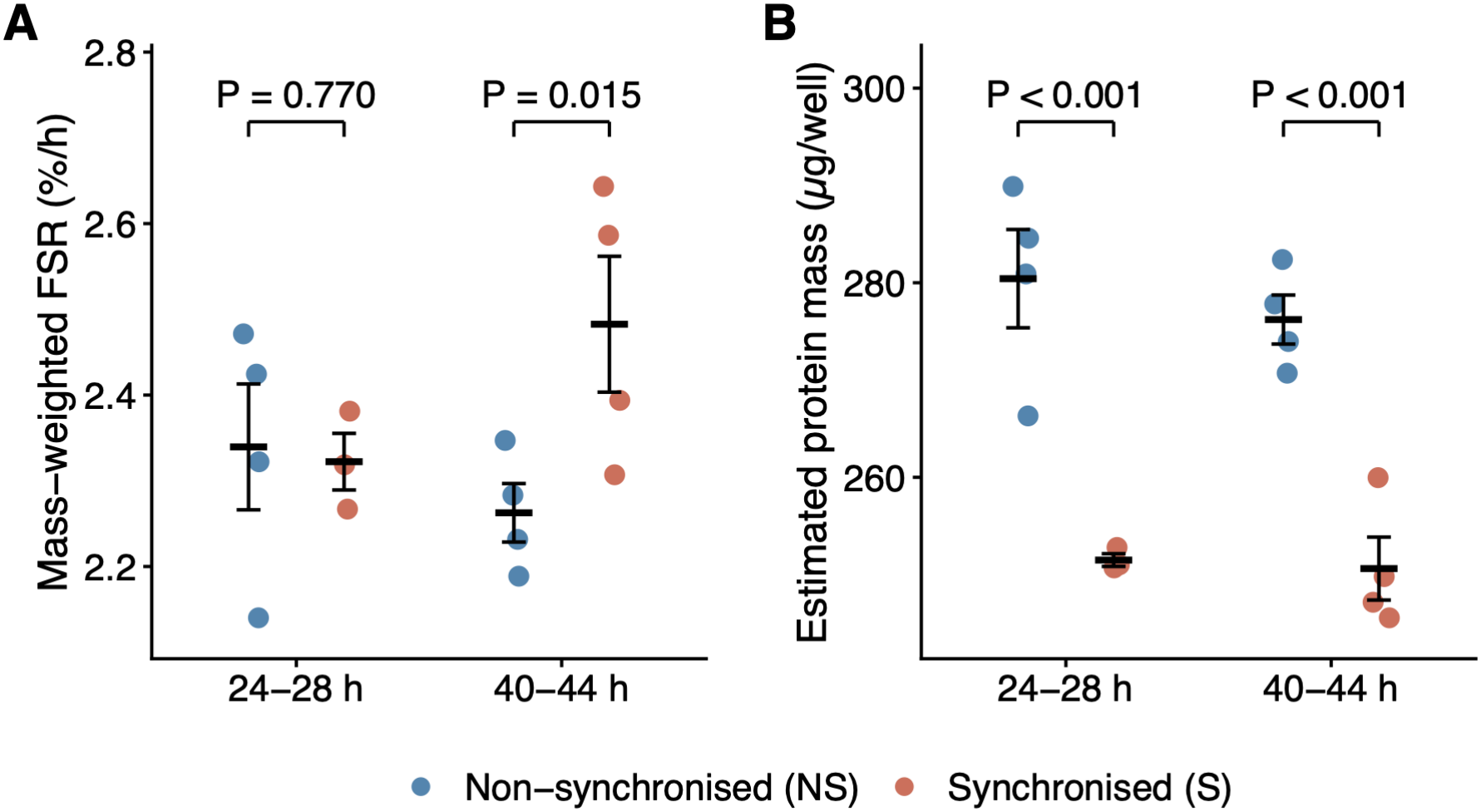
Global protein synthesis and estimated protein mass in synchronised and non-synchronised C_2_C_12_ myotubes. Differentiated C_2_C_12_ myotubes were synchronised (S, red) with dexamethasone or maintained under non-synchronised (NS, blue) conditions. Protein synthesis was measured using deuterium oxide (D_2_O) during two 4 h labelling windows (24–28 h and 40–44 h post-synchronisation). (A) Protein mass-weighted fractional synthesis rate (FSR, %/h) calculated from 149 proteins quantified across all samples. (B) Estimated protein mass (µg/well) of the same proteins. Points represent independent biological samples, with horizontal lines and error bars indicating mean ± SEM. Biological sample sizes were NS 24–28 h, n = 4; S 24–28 h, n = 3; NS 40–44 h, n = 4; and S 40–44 h, n = 4. Statistical comparisons used linear models incorporating synchronisation, labelling window and their interaction. Bracketed P values represent unadjusted S versus NS comparisons within each labelling window.

Estimated protein mass of the 149 commonly quantified proteins was lower in synchronised cultures at both 24–28 h (251.5 ± 0.7 versus 280.4 ± 5.1 µg/well; −10.7 %; P < 0.001) and 40–44 h (250.6 ± 3.2 versus 276.2 ± 2.5 µg/well; −9.5 %; P < 0.001), with no significant synchronisation x window interaction (P = 0.656; Figure 2B). These estimates represent the mass of the quantified protein pool rather than total cellular mass. Sensitivity analysis using the more stringently filtered, high-intensity peptide dataset showed a similar directional response in global protein synthesis (Supplementary Fig. S1; Supplementary Table S2).

### Protein-specific synthesis responses to circadian synchronisation

Having examined global protein synthesis, we next investigated protein-specific FSR, which describes the synthesis rate of an individual protein relative to its existing abundance. To minimise measurement noise and improve the reliability of FSR estimates, we initially restricted the analysis to peptide features with a summed isotopomer (m0–m3) signal intensity exceeding 10^6^ counts. This yielded a dataset of 63 proteins. For each protein, we examined whether the effect of synchronisation on FSR differed between labelling windows (synchronisation x window interaction).

Five proteins exhibited significant interactions following Benjamini–Hochberg (BH) correction (Figure 3A; Supplementary Table S4). Three proteins exhibited positive interactions, indicating a greater ratio of FSR in synchronised relative to non-synchronised myotubes at 40-44 h than at 24-28 h. For lactate dehydrogenase A (LDHA; glycolytic metabolism; log_2_ interaction effect = +4.76, adjusted P = 0.014), FSR was 82 % lower at 24-28 h (P = 0.008) but 4.82-fold higher at 40-44 h (P = 0.002) in synchronised relative to non-synchronised myotubes (Figure 3B). Similarly, myosin regulatory light chain 12B (MYL12B; actomyosin regulation; +1.30, adjusted P = 0.014) FSR was 40 % lower at 24-28 h (P = 0.002) but 47 % higher at 40-44 h (P = 0.008). Filamin A (FLNA; cytoskeletal organisation; +2.39, adjusted P = 0.021) FSR was 75 % lower at 24-28 h (P < 0.001), with no significant difference at 40-44 h (P = 0.345). Conversely, two proteins exhibited negative interactions. Ribosomal protein L18 (RPL18; translation; −2.65, adjusted P = 0.021) FSR was 3.46-fold higher at 24-28 h (P = 0.002) and numerically lower (45 %) at 40-44 h (P = 0.080). Tropomyosin 4 (TPM4; actin filament organisation; −3.47, adjusted P = 0.021) FSR did not differ significantly at 24-28 h (P = 0.214) but was 85 % lower at 40-44 h (P < 0.001). P values for comparisons between synchronised and non-synchronised myotubes at each labelling window are unadjusted.

**Figure 3.**
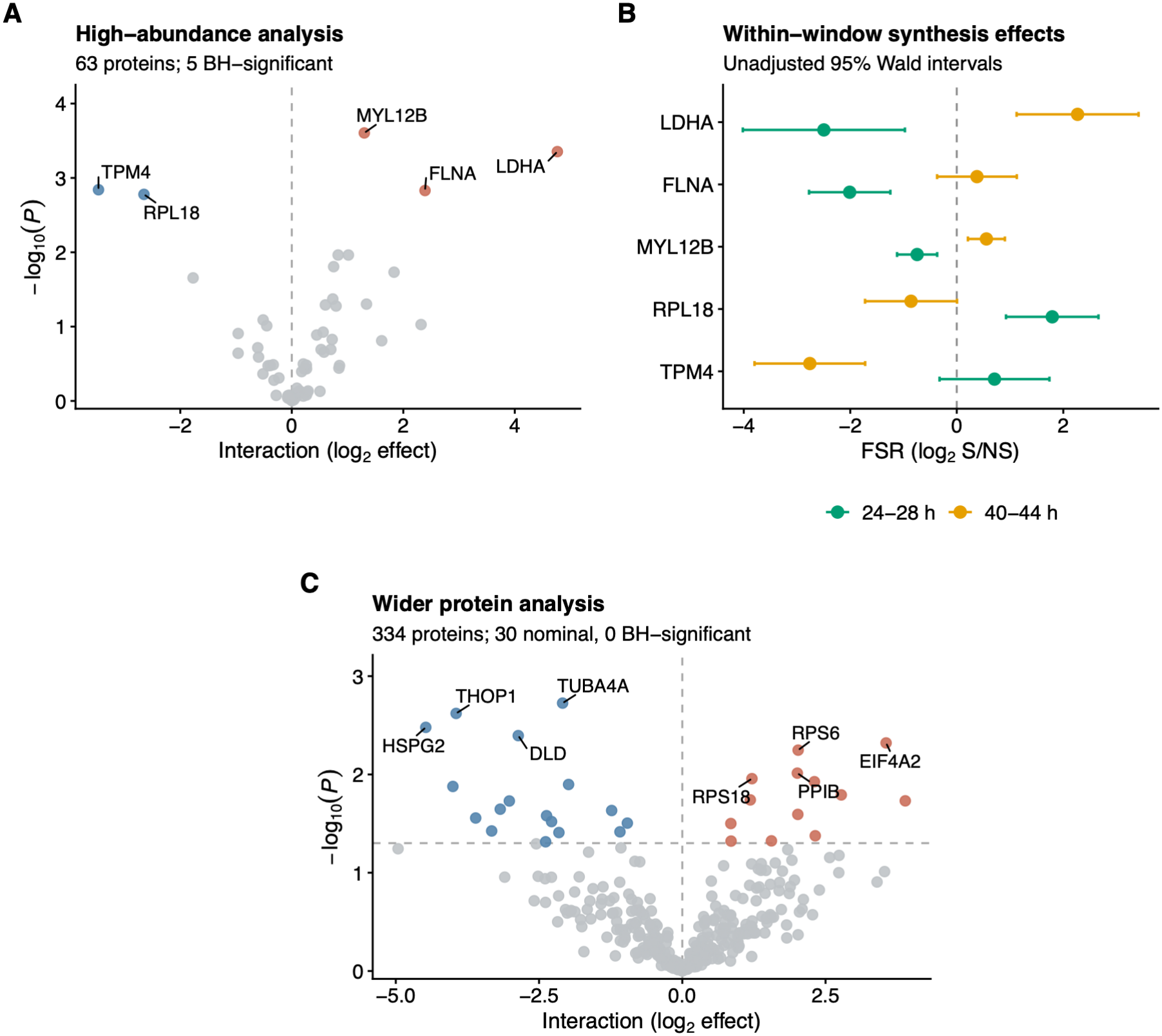
Protein-specific synthesis responses to circadian synchronisation in C_2_C_12_ myotubes. (A) Volcano plot of synchronisation x window interaction estimates (log_2_ effect) against −log_10_(P) for 63 proteins quantified using high intensity peptide features. Five proteins exhibited significant interactions following Benjamini–Hochberg (BH) correction (adjusted P < 0.05). (B) Within window differences in fractional synthesis rate (FSR) between synchronised (S) and non-synchronised (NS) myotubes for the five proteins identified in panel A. Points represent log_2_ S/NS effect estimates with unadjusted 95 % Wald confidence intervals at 24–28 h (green) and 40–44 h (amber). (C) Volcano plot of interaction estimates for the wider dataset of 334 proteins quantified in a minimum of two biological samples per experimental group. Thirty proteins exhibited nominally significant interactions (P < 0.05; horizontal dashed line), although none remained significant following Storey correction. In panels A and C, red and blue indicate positive and negative interactions, respectively, meeting the significance criterion for each analysis, with grey indicating proteins that did not meet these criteria. Positive interaction estimates indicate a greater S/NS FSR ratio during the later labelling window, whereas negative estimates indicate the opposite. Vertical dashed lines indicate zero effect. Biological sample sizes were NS 24–28 h, n = 4; S 24–28 h, n = 3; NS 40–44 h, n = 4; and S 40–44 h, n = 4.

To determine whether similar responses were evident across a wider range of proteins, we examined 334 proteins for which FSR was quantified in a minimum of two biological samples per experimental group. Thirty proteins (9.0 %) exhibited nominally significant synchronisation x window interactions (P < 0.05), although none remained significant following Storey correction (minimum q = 0.273; Figure 3C; Supplementary Table S3). Among the strongest nominal interactions were proteins involved in cytoskeletal organisation (TUBA4A), extracellular matrix organisation (HSPG2), and translation (EIF4A2 and RPS6). Relative to non-synchronised myotubes, TUBA4A FSR was 2.14-fold higher at 24–28 h (P = 0.016) but 50 % lower at 40–44 h (P = 0.018; interaction P = 0.002). Conversely, RPS6 FSR was 2.66-fold higher at 40–44 h (P = 0.006), with no significant difference at 24–28 h (P = 0.184; interaction P = 0.006). These examples illustrate the heterogeneity of protein-specific responses (Supplementary Figure S3A), although neither interaction survived Storey correction.

The exploratory and high-intensity peptide analyses originated from the same experimental samples, but differences in peptide filtering resulted in 56 proteins being quantified in both datasets. Interaction estimates agreed in direction for 45 of these proteins (80.4 %), although correlations were modest (Pearson r = 0.240; Spearman ρ = 0.434; Supplementary Figure S3B), indicating sensitivity to peptide filtering. Across the 334 proteins, little evidence of a linear relationship was observed between synthesis and abundance interaction estimates, whether expressed using estimated absolute (r = −0.056; Supplementary Figure S2) or relative protein abundance (r = 0.005). The involvement of proteins associated with distinct cellular functions in the high-intensity analysis prompted us to examine whether proteins sharing common functions within the wider dataset exhibited similar synthesis responses.

### Functional organisation of protein synthesis responses to circadian synchronisation

To determine whether proteins sharing common cellular functions exhibited similar synthesis responses, selected proteins from the wider dataset of 334 proteins were grouped into seven functional classes (Supplementary Table S5). Within each class, FSR was compared between synchronised and non-synchronised myotubes at each labelling window (Figure 4A). Protein level interaction statistics for each class were then compared against those of the remaining quantified proteins to determine whether particular cellular functions exhibited distinct temporal synthesis responses (Figure 4B). Positive interactions indicate a greater ratio of FSR in synchronised relative to non-synchronised myotubes at 40–44 h than at 24–28 h, with negative interactions indicating the opposite.

**Figure 4.**
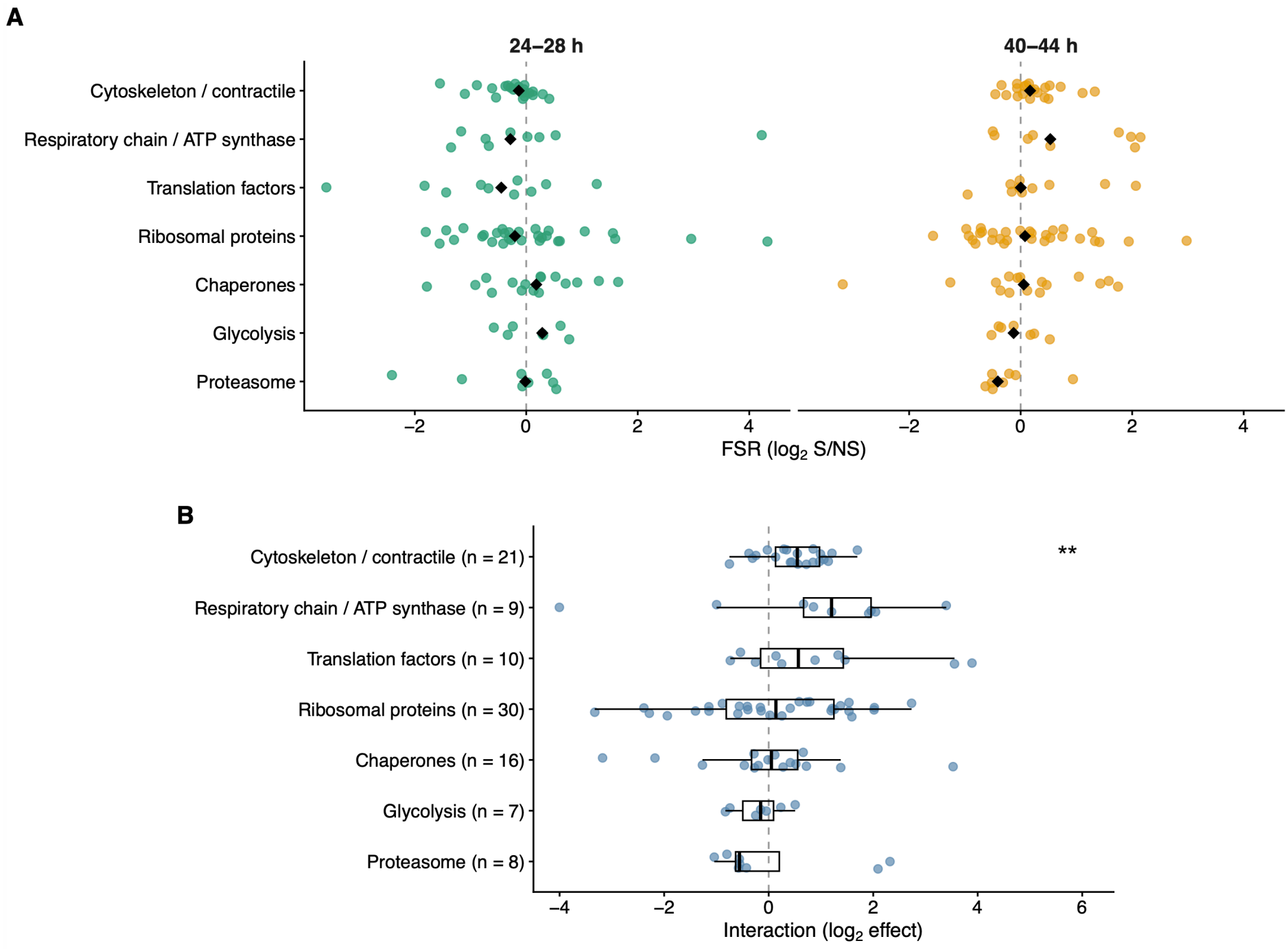
Functional organisation of protein synthesis responses to circadian clock synchronisation in C_2_C_12_ myotubes. (A) Within window differences in fractional synthesis rate (FSR; log_2_ S/NS) between synchronised (S) and non-synchronised (NS) myotubes at 24–28 h (green) and 40–44 h (amber) for seven functional classes selected from the wider dataset of 334 proteins. Individual points represent protein-specific effect estimates, with black diamonds indicating class medians. (B) Synchronisation x window interaction estimates for each functional class. Positive interaction estimates indicate a greater S/NS FSR ratio at 40–44 h than at 24–28 h, whereas negative estimates indicate the opposite. Boxplots show medians and interquartile ranges, with whiskers extending to 1.5 times the interquartile range and individual points representing proteins. Protein counts are indicated in parentheses. Protein level interaction test statistics for each functional class were compared against those of the remaining quantified proteins using two-sided Wilcoxon rank-sum tests, with Benjamini–Hochberg (BH) correction across the seven classes (** indicate BH-adjusted P < 0.01, adjusted P = 0.008 for cytoskeletal and contractile proteins). Vertical dashed lines indicate zero effect. Biological sample sizes were NS 24–28 h, n = 4; S 24–28 h, n = 3; NS 40–44 h, n = 4; and S 40–44 h, n = 4.

For cytoskeletal and contractile proteins (n = 21), the median protein-specific difference in FSR between synchronised and non-synchronised myotubes was −8.9 % at 24–28 h (log_2_ effect = −0.134; IQR: −0.373 to −0.029) and +12.4 % at 40–44 h (+0.169; IQR: −0.054 to +0.441). The proportion of proteins exhibiting higher FSR in synchronised myotubes increased from 5/21 (23.8 %) to 15/21 (71.4 %) (Figure 4A). The median interaction estimate was +0.548 log_2_ units (IQR: +0.131 to +0.972), with positive interactions observed for 16/21 proteins (76.2 %). Interaction statistics were significantly higher than those of the remaining quantified proteins (BH-adjusted P = 0.008; Figure 4B).

Proteins involved in mitochondrial respiration and ATP production (n = 9) exhibited a similar pattern, with median FSR differences of −17.8 % at 24–28 h (log_2_ effect = −0.283; IQR: −0.728 to +0.236) and +44.6 % at 40–44 h (+0.532; IQR: +0.128 to +1.980). The proportion of proteins exhibiting higher FSR in synchronised myotubes increased from 4/9 (44.4 %) to 7/9 (77.8 %). Despite a positive median interaction estimate (+1.203 log_2_ units; IQR: +0.668 to +1.958), interaction statistics did not differ significantly from those of the remaining quantified proteins (BH-adjusted P = 0.239).

Median interaction estimates were positive for translation factors (+0.568 log_2_ units; n = 10) and ribosomal proteins (+0.138; n = 30), negative for glycolytic (−0.154; n = 7) and proteasomal proteins (−0.559; n = 8), and close to zero for chaperones (+0.052; n = 16). However, interaction statistics for these classes did not differ significantly from those of the remaining quantified proteins (all adjusted P ≥ 0.278; Figure 4B). Within window effects, interquartile ranges and adjusted P values are provided in Supplementary Table S5.

To investigate whether distinct synthesis responses extended beyond the selected functional classes, an exploratory Gene Ontology (GO) analysis was performed. None of the 1,267 biological processes remained significant following BH correction (minimum adjusted P = 0.813; Supplementary Figure S6; Supplementary Table S6). These exploratory findings suggest that the temporal synthesis response to synchronisation differs according to protein function, with the clearest evidence observed among proteins involved in cytoskeletal and contractile organisation.

## Discussion

Using stable isotope-based dynamic proteomics, we investigated whether synchronisation of the intrinsic skeletal muscle clock influenced the timing of protein synthesis in differentiated myotubes. Puromycin incorporatation indicated greater global protein synethesis during the later sampling window following synchronisation (Figure 1). Consistent with these observations, D_2_O labelling revealed a higher global fractional synthesis rate (FSR) in synchronised than non-synchronised myotubes during the later labelling window (Figure 2). Protein-specific analysis using high-intensity peptide features identified five proteins with significant interactions, including three involved in cytoskeletal and actomyosin organisation (Figure 3). Subsequent exploratory analysis of the wider proteome provided further evidence of functional specificity, with the strongest functional evidence observed among proteins involved in cytoskeletal and contractile organisation (Figure 4). Thus, suggesting that circadian synchronisation may influence the timing of protein renewal according to cellular function rather than uniformly across the proteome.

The temporal relationship between *Bmal1* promoter activity and puromycin incorporation provided the physiological rationale for selecting the two labelling windows (Figure 1). In mouse skeletal muscle, *Bmal1* expression peaks around the transition from the active to the rest phase, with its trough occurring around the onset of activity (McCarthy *et al*., 2007; Kemler *et al*., 2020). The 24–28 h and 40–44 h labelling windows were therefore interpreted as broadly corresponding to the subjective active and rest phases, respectively (Figure 5). Global FSR was 9.7 % higher in synchronised than non-synchronised myotubes at 40–44 h, consistent with the temporal variation in puromycin incorporation. Interestingly, recent work in mice identified higher basal skeletal muscle protein synthesis and mTOR signalling during the light (resting) phase (Mishima *et al*., 2025), consistent with the direction of our observations. However, the synchronisation x labelling window interaction only approached statistical significance (P = 0.054), limiting conclusions regarding the temporal regulation of global synthesis. Nevertheless, these observations are consistent with evidence that circadian regulation extends beyond transcription, including the direct involvement of BMAL1 in translational control through S6K1-mediated phosphorylation (Lipton *et al*., 2015; James & O’Neill, 2025).

**Figure 5.**
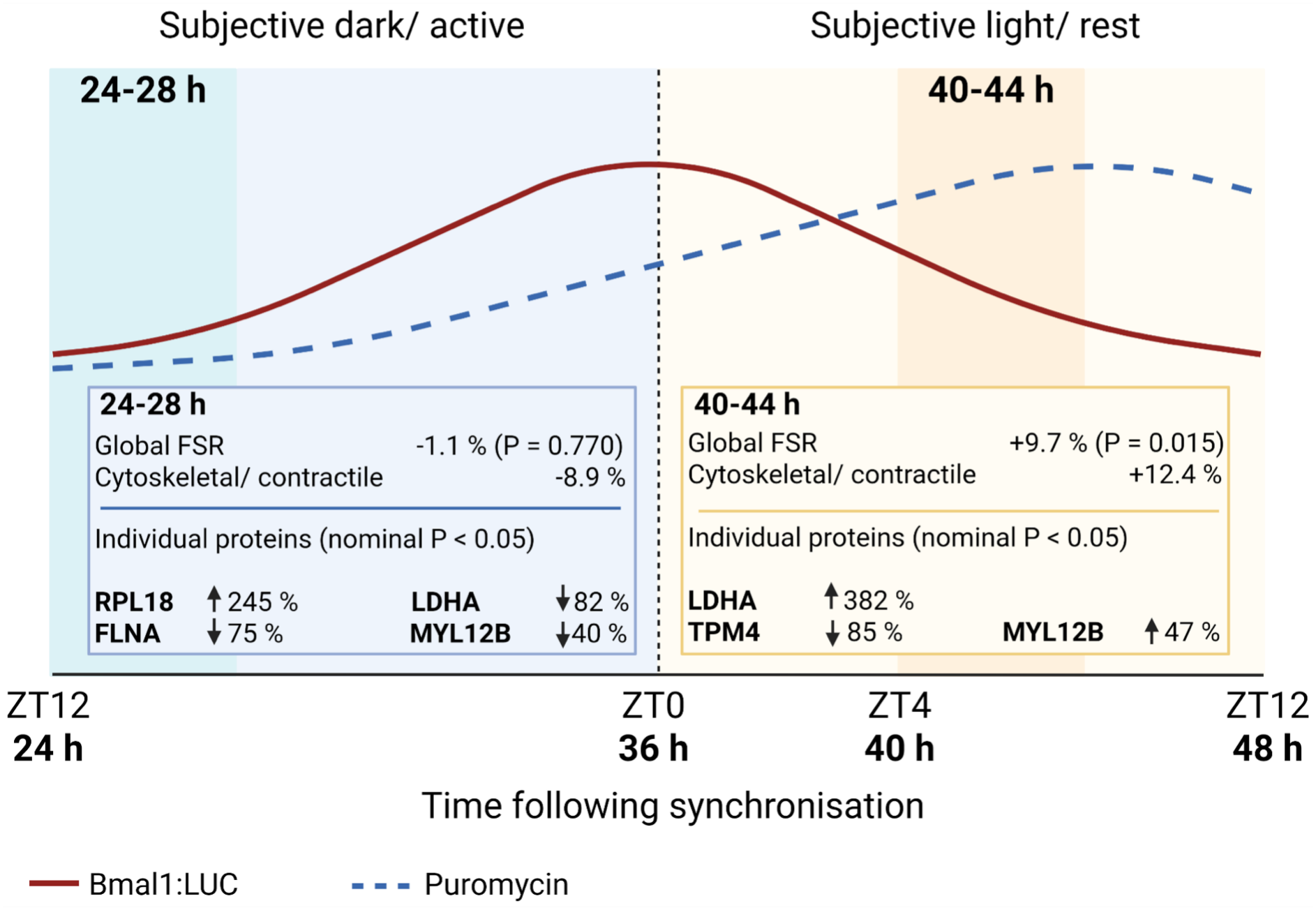
Temporal organisation of protein synthesis responses following circadian synchronisation in C_2_C_12_ myotubes. Schematic representations of Bmal1 promoter driven bioluminescence (solid red line) and puromycin incorporation (dashed blue line) illustrating their temporal relationship following dexamethasone synchronisation. Shaded regions indicate the two 4 h D_2_O labelling windows (24–28 h and 40–44 h), broadly corresponding to the subjective active and rest phases. Values represent percentage differences in fractional synthesis rate (FSR) between synchronised and non-synchronised myotubes, expressed as protein-mass-weighted global FSR and median protein-specific FSR for cytoskeletal and contractile proteins. The global synchronisation x window interaction was not statistically significant (P = 0.054), whereas interaction statistics for cytoskeletal and contractile proteins differed significantly from those of the remaining quantified proteome (BH-adjusted P = 0.008). Individual protein annotations indicate nominally significant differences between synchronisation conditions at each labelling window (unadjusted P < 0.05) for proteins exhibiting significant interactions in the high-intensity peptide analysis. Upward and downward arrows indicate higher and lower FSR in synchronised myotubes, respectively. Zeitgeber time (ZT) alignment is inferred from the temporal profile of Bmal1 promoter activity.

The higher FSR at 40–44 h, despite lower estimated protein mass in synchronised myotubes (Figure 2), highlights the distinction between protein synthesis and net protein accumulation. Recent evidence in zebrafish demonstrates that the intrinsic muscle clock regulates protein degradation through the ubiquitin–proteasome system and autophagy (Kelu & Hughes, 2025). However, as protein degradation was not measured here and differences in protein recovery cannot be excluded, the lower estimated protein mass cannot be confidently attributed to altered protein turnover. However, the higher FSR indicates that a greater proportion of the quantified protein pool was synthesised per hour, raising the question of whether this response was distributed uniformly across the proteome or preferentially associated with particular cellular functions.

The most prominent functional response in our data involved proteins associated with cytoskeletal and contractile organisation (Figure 4). Relative to non-synchronised myotubes, the median protein-specific FSR of the cytoskeletal and contractile proteins was 8.9 % lower in synchornised myotubes at 24–28 h but 12.4 % higher at 40–44 h. This shift towards higher synthesis during the later labelling window was a distinguhing feature of the cytoskeletal and contractile protins relative to the remaining quantified proteins (BH-adjusted P = 0.008; Figure 4). Previous studies have demonstrated the importance of the intrinsic skeletal muscle clock for maintaining muscle structure and function (Schroder *et al*., 2015), including regulation of titin splicing through RNA-binding motif protein 20 (RBM20) (Riley *et al*., 2022). Our findings raise the possibility that temporal differences in protein synthesis also contribute to structural maintenance. Temporal coordination of synthesis may be particularly important for cytoskeletal and contractile proteins, given the complexity of assembling and mainating these highly organised multiprotein structures. Of particular interest within the high-intensity peptide analysis was Myosin regulatory light chain 12B (MYL12B), a regulatory light chain associated with non-muscle myosin II stability and cellular dynamics (Park *et al*., 2011). Its synthesis response may therefore be relevant to cytoskeletal organisation and intracellular movement, although neither myosin activity nor contractile function was measured.

Protein-specific responses also involved Lactate dehydrogenase A (LDHA) and 60S ribosomal protein L18 (RPL18), associated with glycolytic metabolism and ribosomal function. These observations are relevant given the established role of the skeletal muscle clock in coordinating substrate metabolism (Hodge *et al*., 2015; Dyar *et al*., 2018) and evidence linking circadian regulation to ribosome biogenesis and translation (Jouffe *et al*., 2013; Lipton *et al*., 2015). However, significant protein-specific interactions were restricted to the analysis using high-intensity peptide features, prioritising measurement reliability over proteome coverage, with none surviving multiple-testing correction in the wider dataset. Furthermore, neither the metabolic nor translation related functional classes differed significantly from the remaining proteome, and GO analysis identified no significant biological processes following correction. Consequently, these individual proteins represent candidates for further investigation rather than evidence of coordinated regulation of their respective pathways.

A major advantage of dynamic proteomics is its ability to resolve changes in protein synthesis that cannot be inferred from protein abundance alone. Protein abundance reflects the balance between synthesis and degradation, and changes in these processes need not produce corresponding changes in abundance (Hesketh *et al*., 2020; Stead *et al*., 2025). This distinction is supported by the weak correlations between synthesis and abundance responses in the present study (Figure S2). Seinkmane et al. (2024) has also previously demonstrated that daily variation in protein synthesis and degradation can facilitate rhythmic protein renewal without substantial oscillations in abundance. Previous dynamic proteomic studies have also identified differences in the synthesis and degradation of individual proteins during myogenic differentiation and replicative ageing (Stansfield *et al*., 2021; Brown *et al*., 2022). Although protein degradation was not measured in the present study, our findings highlight the importance of distinguishing how much of a protein is present from when it is synthesised. Dynamic proteomics therefore provides an important opportunity to investigate the temporal regulation of muscle proteome renewal that would otherwise be overlooked using conventional abundance based approaches.

There are several limitations to our work that should be acknowledged. Although the sampling windows were informed by independent measurements of circadian reporter activity and protein synthesis, and D_2_O exposure did not measurably alter reporter rhythmicity; two sampling windows cannot establish circadian rhythmicity in protein-specific synthesis. Furthermore, non-synchronised myotubes retain intrinsic cellular clocks, and potential effects of dexamethasone independent of clock synchronisation cannot be excluded. Modest biological replication, the estimation of baseline isotopomer distributions in the absence of unlabelled samples, and the sensitivity of individual FSR estimates to peptide filtering also warrant caution. Future studies incorporating more frequent sampling, direct manipulation of the molecular clock and independent measurements of protein degradation will be necessary to establish clock dependence and the physiological consequences of these responses.

In conclusion, circadian synchronisation was associated with differences in protein synthesis in skeletal muscle cells, with the clearest functional evidence observed among proteins involved in cytoskeletal and contractile organisation. These findings identify temporal regulation of structural protein renewal as a candidate mechanism linking the skeletal muscle clock to muscle homeostasis and highlight the complementary value of protein synthesis and abundance measurements in circadian physiology.

## Statements and Declarations

## Data availability statement

The data that support the findings of this study are available from the corresponding author upon request.

## Author Contributions

S.J.H., K.A.E., J.G.B. conceived and designed the research. S.J.H. performed the experiments. S.J.H. and J.G.B. analysed the data. S.J.H. interpreted the results of experiments. S.J.H. prepared figures. S.J.H. drafted manuscript. S.J.H., K.A.E., and J.G.B. edited and revised the manuscript. S.J.H., K.A.E., J.G.B. approved the final version of the manuscript. All authors agree to be accountable for all aspects of the work. All persons designated as authors qualify for authorship, and all those who quality for authorship are listed.

## Acknowledgments

The authors thank Dr Denise Kemler for generating the stable Bmal1::Luc C_2_C_12_ reporter cell line used in this study.

