## Supplementary for "Dynamic proteomics reveals protein-specific responses to circadian synchronisation in skeletal muscle cells"

### Supplementary Data File

This Supplementary data file contains all Supplementary Table (Tables S1-S6) titles and footnote information, and all Supplementary Figure (Figures S1-S6) titles and legends.

#### Supplementary Table Footnotes

**Supplementary Table S1. Sample level protein synthesis measurements and proteomic coverage in synchronised and non-synchronised $C_2C_{12}$ myotubes.**

Individual sample measurements of protein synthesis and estimated protein mass in differentiated $C_2C_{12}$ myotubes following dexamethasone synchronisation (S) or under non-synchronised (NS) conditions. Measurements were obtained during 4 h deuterium oxide ($D_2O$) labelling windows at 24–28 h and 40–44 h following treatment. The common protein panel comprised 149 proteins consistently quantified across all 15 biological samples and was used to calculate protein-mass-weighted fractional synthesis rate (k, $h^{-1}$), estimated protein mass (µg/well) and total absolute synthesis rate (ASR, µg/well/h). Mass-weighted fractional synthesis rate (FSR, %/h) and estimated protein mass are presented in Figure 2. Additional ASR estimates include all proteins quantified within each individual sample, resulting in variable proteomic coverage. The common panel fraction represents the number of common proteins divided by the total number of proteins quantified in each sample. Measurements from the high-abundance dataset correspond to the sensitivity analyses presented in Supplementary Figure S1C–D. Biological sample sizes were NS 24–28 h, n = 4; S 24–28 h, n = 3; NS 40–44 h, n = 4; and S 40–44 h, n = 4. Group level descriptive statistics are reported as sample size (n), mean, standard deviation (SD), and standard error of the mean (SEM), stratified by synchronisation condition and labelling window. These descriptive statistics are distinct from the model derived effect estimates reported in Supplementary Table S2.

**Supplementary Table S2. Statistical comparisons of global protein synthesis and estimated protein mass following circadian synchronisation.**

Model derived comparisons of protein-mass-weighted fractional synthesis rate (k), estimated protein mass and total absolute synthesis rate (ASR) in synchronised (S) and non-synchronised (NS) $C_2C_{12}$ myotubes during the 24–28 h and 40–44 h labelling windows. Results are presented for the primary common-protein analysis (149 proteins consistently quantified across all samples) and the high-abundance sensitivity analysis. Statistical models incorporated synchronisation, labelling window and their interaction. Contrasts include the synchronisation x window interaction, S versus NS comparisons within each labelling window, and comparisons between labelling windows within each synchronisation condition. Effect estimates are expressed on the $\log_2$ scale, with corresponding standard errors (SE), degrees of freedom (df), t statistics, unadjusted P values and adjusted P values, where provided. Percentage changes were calculated as (2^$\log_2$ effect − 1) x 100. Positive effects indicate higher values in S relative to NS cultures for within-window comparisons, or higher values at 40–44 h relative to 24–28 h for between-window comparisons. Interaction estimates represent differences in the synchronisation effect between labelling windows.

**Supplementary Table S3. Protein-specific fractional synthesis responses to circadian synchronisation across two labelling windows in $C_2C_{12}$ myotubes.**

Complete model derived statistical results for 334 proteins quantified in a minimum of three biological samples per experimental group. Protein-specific synthesis rate constants ($k$, $h^{-1}$) were analysed using statistical models incorporating synchronisation (S versus NS), labelling window (24–28 h and 40–44 h) and their interaction. Results include $\log_2$ effect estimates, standard errors, test statistics, unadjusted P values, and Benjamini–Hochberg (BH)-adjusted P values for the reported contrasts. Positive and negative within window effects indicate higher and lower fractional synthesis rates, respectively, in synchronised relative to non-synchronised myotubes. Positive interaction estimates indicate a greater S/NS fractional synthesis rate ratio at 40–44 h than at 24–28 h, with negative estimates indicating the opposite. Thirty proteins exhibited nominally significant interactions ($P < 0.05$), although none remained significant following BH correction (Figure 3C).

**Supplementary Table S4. Protein-specific fractional synthesis responses within the high abundance sensitivity analysis.**

Complete model derived statistical results for 63 proteins quantified using high intensity peptide features. Results include synchronisation x labelling window interactions and synchronised (S) versus non-synchronised (NS) comparisons within each labelling window (24–28 h and 40–44 h), with corresponding $\log_2$ effect estimates, standard errors, test statistics, unadjusted P values, and Benjamini–Hochberg (BH)-adjusted P values. Five proteins (LDHA, FLNA, MYL12B, RPL18, and TPM4) exhibited significant interactions following BH correction (Figure 3A), with their corresponding within window effect estimates presented in Figure 3B. The high-abundance analysis represents a more stringent filtering approach applied to the original proteomic dataset rather than an independent experimental validation. Protein selection criteria and statistical modelling procedures are described in the Methods.

**Supplementary Table S5. Functional classification and synthesis responses to circadian synchronisation in $C_2C_{12}$ myotubes.**

Sheet A – Descriptive statistics for synchronisation effects at 24–28 h and 40–44 h and their interaction.

Sheet B – Proteins assigned to seven functional classes, with corresponding accession identifiers.

Sheet C – Statistical comparisons of protein level interaction statistics within each functional class against the remaining quantified proteins.

Synchronisation effects are model-derived $\log_2$ differences in fractional synthesis rate (FSR) between synchronised (S) and non-synchronised (NS) myotubes. Positive values indicate higher FSR in synchronised myotubes. Positive interaction estimates indicate a greater S/NS FSR ratio at 40–44 h than at 24–28 h, with negative estimates indicating the opposite. In Sheet A, n indicates the number of proteins; median_log2, q1 and q3 represent the median and 25th and 75th percentiles, respectively; and n_positive and pct_positive indicate the number and percentage of positive effects. In Sheet C, two-sided Wilcoxon rank-sum tests compared protein level interaction t statistics within each functional class against those of the remaining quantified proteins. The variables p, delta and BH_p represent the unadjusted P value, rank-biserial effect size and Benjamini–Hochberg (BH)-adjusted P value across the seven comparisons, respectively. Positive rank-biserial effect sizes indicate a tendency towards higher interaction statistics within the functional class relative to the remaining quantified proteins. These analyses were exploratory and used protein-level estimates rather than independent biological replicates (Figure 4).

**Supplementary Table S6. Exploratory Gene Ontology biological process analysis of protein synthesis responses to circadian synchronisation in $C_2C_{12}$ myotubes.**

Gene Ontology (GO) biological process analysis was performed using protein level synchronisation x labelling window interaction t statistics from the wider dataset of 334 proteins. Two-sided Wilcoxon rank-sum tests compared interaction statistics for proteins annotated to each GO term against those of the remaining quantified proteins. GOID identifies the GO term; Description provides its biological process annotation; n indicates the number of quantified proteins assigned to the term; p represents the unadjusted P value; delta represents the rank-biserial effect size; and BH_p represents the Benjamini–Hochberg (BH)-adjusted P value. Positive rank-biserial effect sizes indicate a tendency towards higher interaction statistics among proteins associated with the GO term relative to the remaining quantified proteins. None of the 1,267 biological processes examined remained statistically significant following BH correction (minimum adjusted $P = 0.813$). The eight GO terms with the lowest unadjusted P values are presented in Supplementary Figure S6. These analyses were exploratory and do not establish coordinated regulation of protein synthesis within biological pathways.

### Supplementary Figures

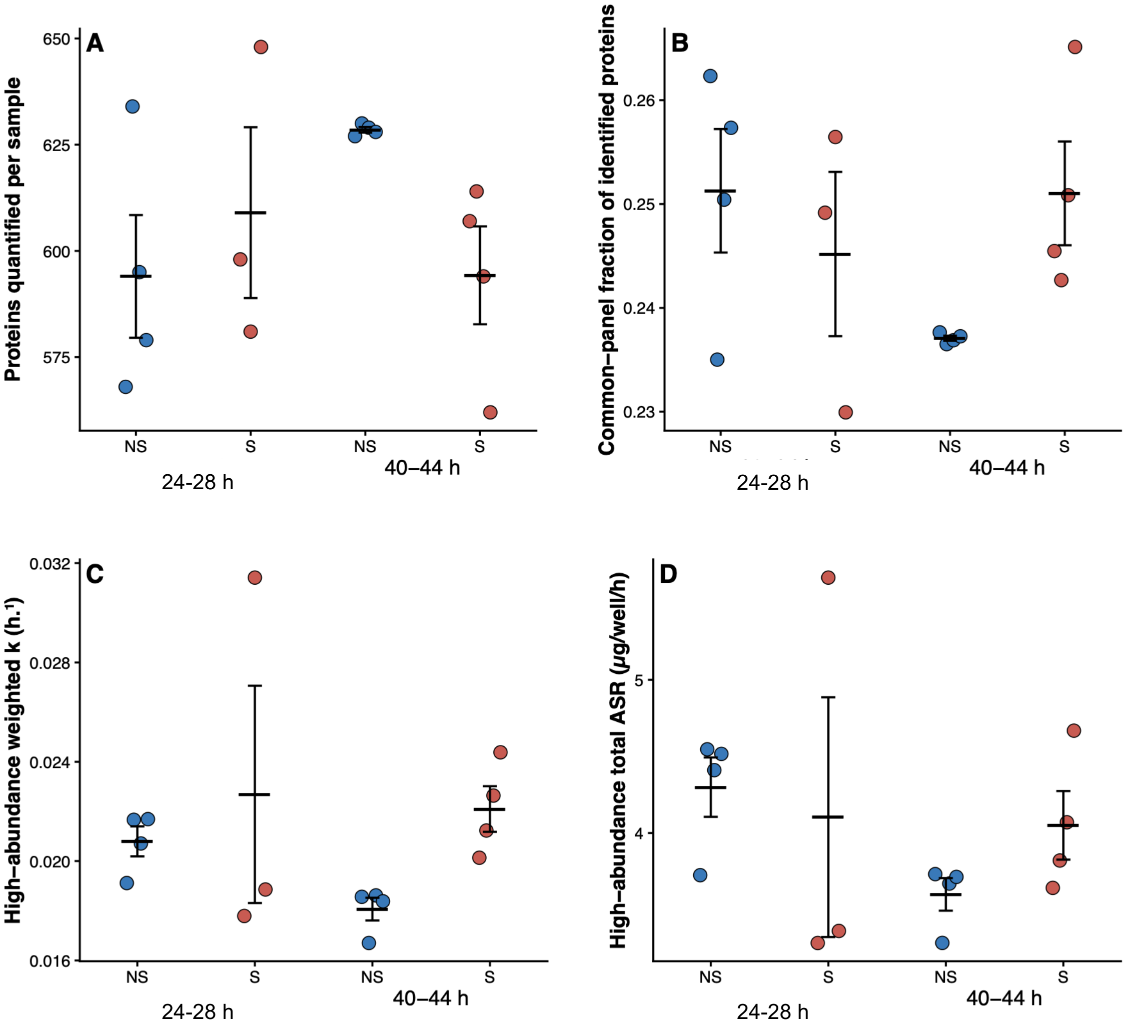


**Supplementary Figure S1. Proteomic coverage and sensitivity of global protein synthesis estimates to protein selection.**

(A) Number of proteins quantified within each biological sample from non-synchronised (NS) and synchronised (S) $C_2C_{12}$ myotubes during the 24–28 h and 40–44 h labelling windows. (B) Proportion of proteins quantified within each sample represented by the 149 proteins consistently quantified across all samples and used for the primary global synthesis analysis (Fig. 2). (C) Protein-mass-weighted fractional synthesis rate constant ($k$, $h^{-1}$) and (D) total absolute synthesis rate (ASR, µg/well/h) calculated using the high abundance protein dataset as a sensitivity analysis. Individual points represent biological samples (NS 24–28 h, $n = 4$; S 24–28 h, $n = 3$; NS 40–44 h, $n = 4$; S 40–44 h, $n = 4$); horizontal lines and error bars indicate mean ± SEM. The high abundance analysis represents an alternative filtering approach applied to the orginal dataset rather than an independent experimental validation. Protein selection criteria and associated statistical results are provided in Supplementary Table S2.

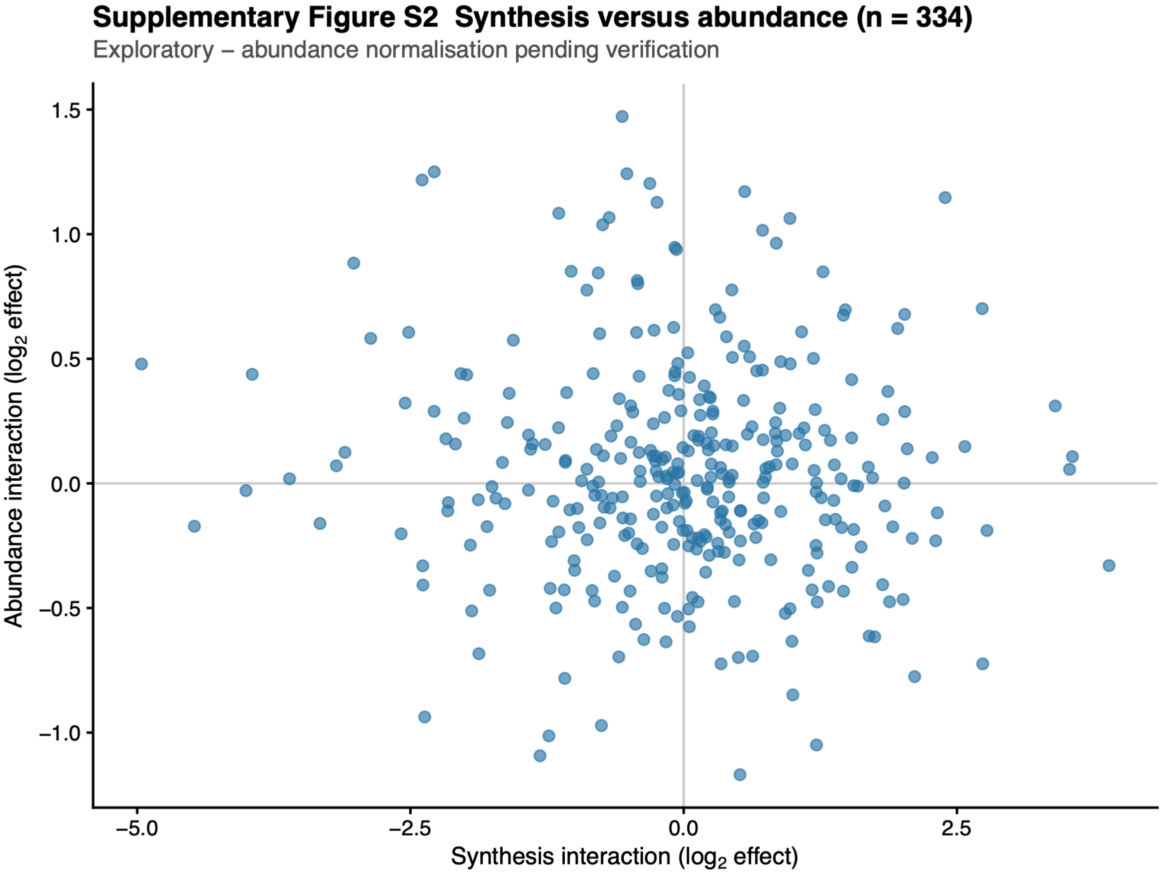


**Supplementary Figure S2. Relationship between protein synthesis and abundance responses to circadian synchronisation in $C_2C_{12}$ myotubes.**

Comparison of synchronisation x labelling window interaction estimates for fractional protein synthesis and protein abundance across 334 matched proteins. Each point represents an individual protein, with model derived effects expressed on the $\log_2$ scale. Positive and negative values indicate more positive or negative synchronisation responses at 40–44 h relative to 24–28 h, respectively. Dashed reference lines indicate no interaction effect.

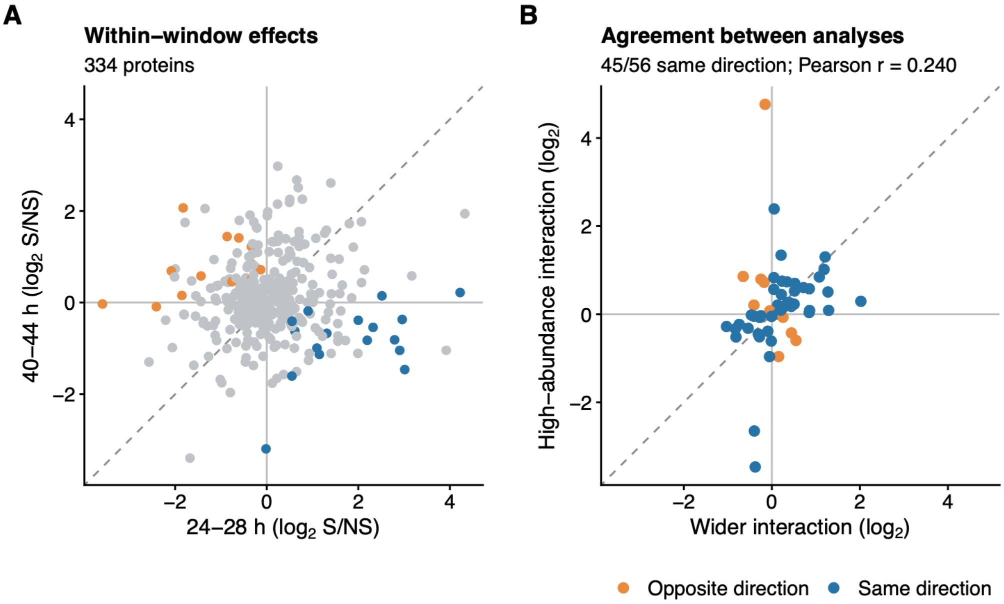


**Supplementary Figure S3. Comparison of protein-specific synthesis responses between labelling windows and analytical filtering approaches.**

(A) Effects of synchronisation on fractional synthesis rate (FSR; $\log_2$ S/NS) at 24–28 h and 40–44 h for 334 proteins. Colours correspond to Figure 3C, with red and blue indicating nominally significant positive and negative synchronisation x window interactions ($P < 0.05$), respectively, and grey indicating non-significant interactions. The dashed diagonal indicates equal effects between labelling windows, whilst horizontal and vertical lines indicate zero effect. (B) Comparison of synchronisation x window interaction estimates for the 56 proteins quantified in both the wider and high-abundance analyses. Interaction estimates agreed in direction for 45 proteins (80.4 %; Pearson $r = 0.240$; Spearman $\rho = 0.434$). The dashed diagonal indicates identical interaction estimates between analyses.

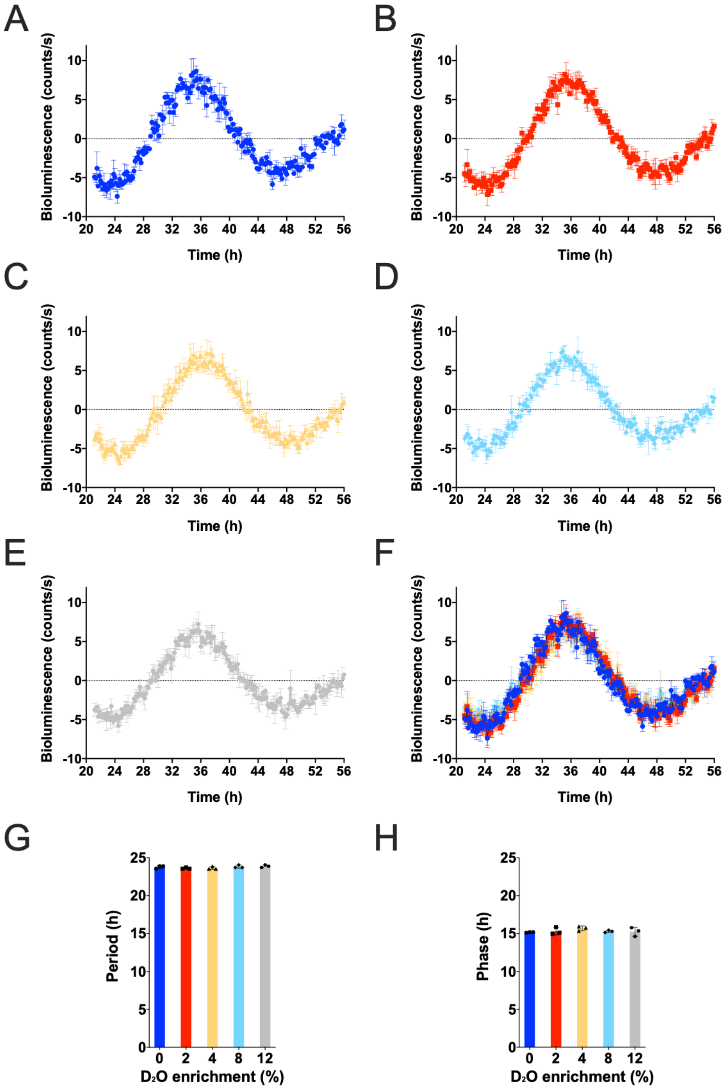


**Supplementary Figure S4. Four hour exposure to deuterium oxide does not measurably alter circadian bioluminescence rhythms in Bmal1:Luc $C_2C_{12}$ myotubes.**

Bmal1::Luc stable $C_2C_{12}$ myoblasts were differentiated into myotubes and exposed to differentiation medium containing increasing concentrations of deuterium oxide ($D_2O$) for 4 h to determine whether the isotopic tracer used for protein synthesis measurements altered circadian clock output. Cells were treated with 0% $D_2O$, 2% $D_2O$, 4% $D_2O$, 8% $D_2O$, or 12% $D_2O$ (n = 3 biological replicates per condition), and circadian rhythmicity was assessed using real-time Bmal1 promoter driven bioluminescence recordings analysed in *JTK cycle*. **(A–E)** Representative baseline subtracted bioluminescence traces from Bmal1:Luc $C_2C_{12}$ myotubes exposed to 0%, 2%, 4%, 8%, or 12% $D_2O$, respectively. Data are shown across the analysed recording window, with individual biological replicates displayed as points and the group mean shown as the overlaid trace. All $D_2O$ concentrations maintained clear circadian oscillations in Bmal1-driven bioluminescence, with no visible disruption of rhythmic waveform following short duration exposure. **(F)** Overlay of the mean bioluminescence traces across all $D_2O$ concentrations. The strong alignment of the oscillatory profiles indicates that increasing $D_2O$ concentration did not produce an appreciable shift in circadian waveform or timing over the 4 h exposure. **(G)** Quantification of circadian period across $D_2O$ concentrations. Period length remained consistent across 0–12% $D_2O$, indicating that short duration $D_2O$ exposure did not measurably alter the intrinsic circadian cycle length of differentiated Bmal1:Luc $C_2C_{12}$ myotubes. **(H)** Quantification of circadian phase across $D_2O$ concentrations. Circadian phase was preserved across all $D_2O$ concentrations, demonstrating that 4 h exposure to $D_2O$ did not induce a detectable phase shift in the Bmal1 reporter rhythm.

These data show that acute $D_2O$ exposure, including the 4% $D_2O$ concentration used for metabolic labelling in the main experiment, did not measurably perturb Bmal1-driven circadian rhythmicity in differentiated $C_2C_{12}$ myotubes. This validation supports the use of 4% $D_2O$ as an isotopic tracer for dynamic proteomic analysis without introducing detectable artefacts in circadian phase or period.

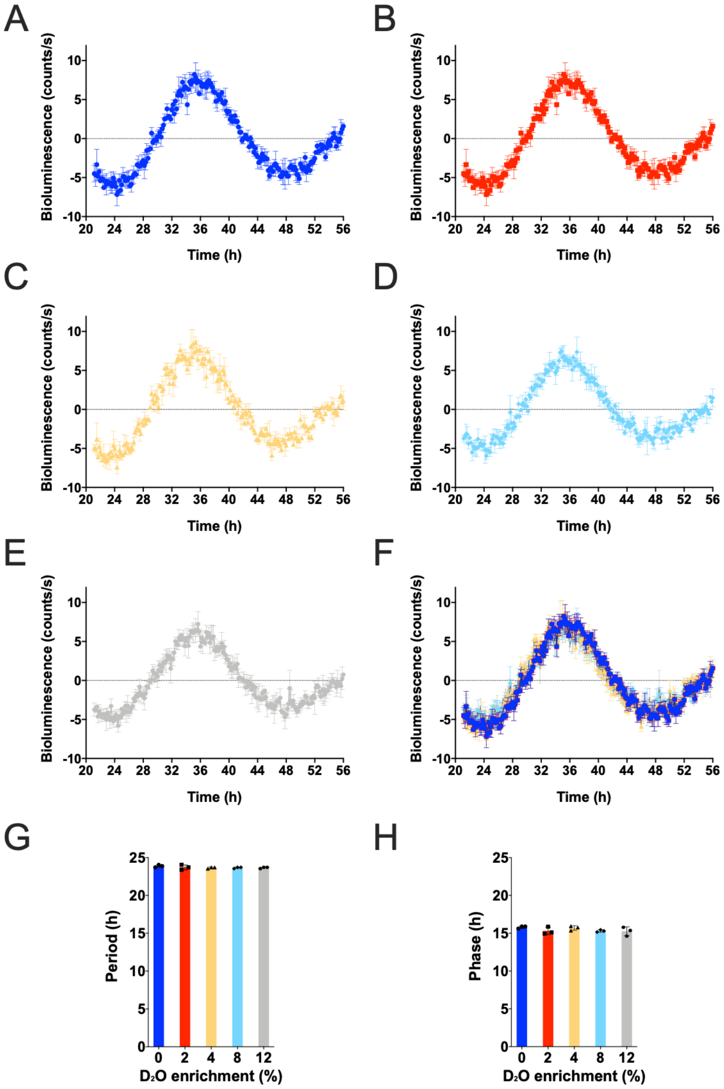


**Supplementary Figure S5. Prolonged 24-hour exposure to deuterium oxide does not disrupt circadian bioluminescence rhythms in Bmal1:Luc $C_2C_{12}$ myotubes.**

To determine whether extended exposure to deuterium oxide ($D_2O$) influenced circadian clock output, differentiated Bmal1:Luc $C_2C_{12}$ myotubes were exposed to differentiation medium containing 0%, 2%, 4%, 8%, or 12% $D_2O$ for 24 h (n = 3 biological replicates per condition). Real-time Bmal1 promoter-driven bioluminescence was then used to assess whether prolonged $D_2O$ exposure altered circadian oscillation pattern, period, or phase via analysis in *JTK cycle* in the same manner as Figure S4. **(A–E)** Representative baseline subtracted bioluminescence traces from Bmal1:Luc $C_2C_{12}$ myotubes exposed to 0%, 2%, 4%, 8%, or 12% $D_2O$, respectively, for 24 h. Across all $D_2O$ concentrations, cells maintained robust oscillatory Bmal1 reporter activity, indicating that extended $D_2O$ exposure did not abolish or visibly dampen circadian rhythmicity. **(F)** Overlay of mean bioluminescence traces for all $D_2O$ exposure conditions. The close alignment of the oscillatory profiles demonstrates that prolonged $D_2O$ exposure did not produce a marked shift in circadian waveform relative to control conditions. **(G)** Quantification of circadian period following 24 h $D_2O$ exposure. Period length remained stable across the full range of $D_2O$ concentrations tested, including concentrations above those used in the main metabolic labelling experiment. These data indicate that prolonged $D_2O$ exposure did not alter the intrinsic circadian period of differentiated Bmal1:Luc $C_2C_{12}$ myotubes. **(H)** Quantification of circadian phase following 24 h $D_2O$ exposure. Phase estimates were comparable across all $D_2O$ concentrations, demonstrating that prolonged exposure to $D_2O$ did not induce a detectable phase shift in Bmal1 promoter driven circadian output.

These data provide an extended exposure validation demonstrating that $D_2O$ does not measurably perturb circadian clock function in differentiated $C_2C_{12}$ myotubes, even at concentrations and exposure durations exceeding those used for the main dynamic proteomics experiment. Together with Supplementary Figure S4, these findings support the conclusion that the 4 h exposure to 4% $D_2O$ used for protein synthesis labelling was unlikely to confound interpretation of synchronisation dependent changes in protein synthesis.

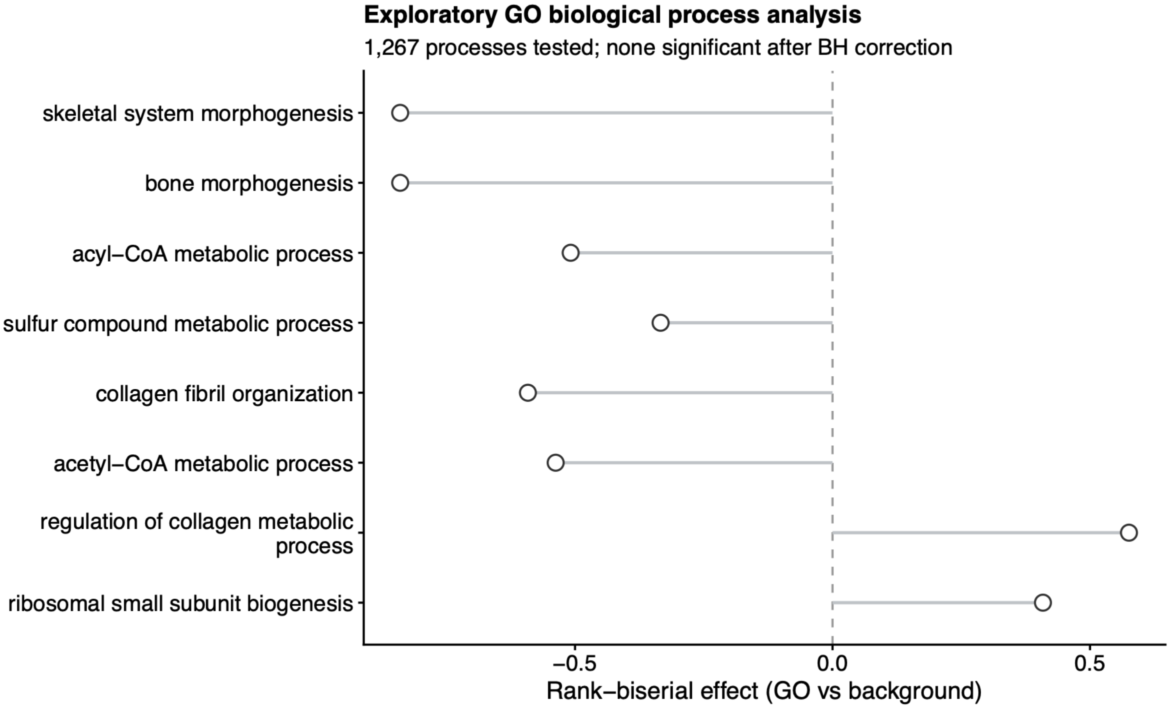


**Supplementary Figure S6. Exploratory Gene Ontology (GO) biological process analysis of protein synthesis responses to circadian synchronisation.**
Rank-biserial effect sizes are shown for eight GO biological processes identified from the wider dataset of 334 proteins. Protein-level synchronisation x window interaction statistics for proteins associated with each GO term were compared against those of the remaining quantified proteins using two-sided Wilcoxon rank-sum tests. Positive and negative effect sizes indicate a tendency towards higher and lower interaction statistics, respectively, relative to the remaining quantified proteins. The vertical dashed line indicates zero effect. None of the 1,267 biological processes examined remained statistically significant following Benjamini–Hochberg correction (minimum adjusted $P = 0.813$). Complete GO analysis results are provided in Supplementary Table S6.
